# Morphology-enhanced whole-slide reconstruction of cell-resolved spatial transcriptomes

**DOI:** 10.64898/2026.12.15.774075

**Authors:** Jialin Sun, Ziqi Chen, Ming Shen, Xinyan Fang, Xiaojun Jin, Jiashun Xiao, Jingsi Ming

## Abstract

Spatial transcriptomics enables in situ profiling of gene expression within tissue architecture; however, current platforms remain constrained by inherent trade-offs among spatial resolution, gene coverage, and experimental cost. Sequencing-based technologies, such as Visium, provide broad transcriptomic coverage, yet capture only multicellular spot-level signals and leave inter-spot regions unmeasured, limiting cell-resolved interpretation across whole tissue sections. Here, we present MorEST, a morphology-enhanced computational framework designed for whole-slide reconstruction of cell-resolved spatial transcriptomes from low-resolution spatial transcriptomics data. MorEST integrates spot-level expression profiles, H&E histology images, and single-cell reference data to infer cell identities and cell-level gene-expression in both measured and unmeasured regions, thereby generating continuous cell-resolved atlases. Across benchmarking and real datasets, MorEST consistently outperforms existing methods in cell-type localization, gene expression reconstruction, heterogeneity preservation, and spatial structure recovery. Furthermore, downstream analyses demonstrate the broad utility of MorEST in enabling biologically interpretable characterization of spatial niches, marker-gene programs, and cell-cell communication.

## Introduction

Spatial transcriptomics has enabled the profiling of gene expression within intact tissue architecture, providing a powerful approach for investigating cellular composition, tissue organization, microenvironmental heterogeneity, and disease-associated molecular programs[1, 2]. By linking molecular measurements with spatial context, these technologies have become important tools for characterizing cellular interactions and functional tissue niches in both health and disease[3, 4].

Despite these advances, spatial transcriptomics technologies face important trade-offs among spatial resolution, molecular coverage, and experimental cost. Conventional sequencing-based platforms, such as Visium, measure gene expression at the spot level, with each spot containing multiple cells and therefore capturing a mixture of cellular signals rather than individual cell expression profiles[5–7]. Moreover, transcriptomic measurements are restricted to discrete capture spots, leaving cells in intervening tissue regions without direct gene-expression measurements[8, 9]. Consequently, analyses confined to measured spots provide an incomplete representation of the tissue, potentially missing cellular populations and spatial relationships that extend across measured and unmeasured regions. Although newer technologies offer finer spatial resolution, obtaining sensitive, transcriptome-wide measurements at single-cell resolution across large tissue sections remains challenging[4, 10]. High-resolution in situ platforms, such as Xenium, enable transcript localization at single-cell or subcellular resolution but typically rely on predefined gene panels[10]. These limitations have motivated the development of computational approaches to enhance low-resolution spatial transcriptomics data toward cell-resolved representations[11–15]. Such reconstruction requires not only resolving the cellular composition of individual spots but also recovering the spatial locations, identities, and gene-expression profiles of individual cells throughout the tissue section.

Histological images provide a complementary source of information for this task because they capture tissue structures at substantially finer spatial resolution than conventional spot-based transcriptomic measurements[8, 16]. In particular, H&E-stained images reveal nuclear positions, cellular morphology, tissue texture, and local architectural context[8, 15]. These features can help distinguish cellular populations, guide the assignment of cell types to spatial locations, and provide additional constraints for reconstructing gene-expression patterns[8, 14, 15]. Importantly, histological images also cover tissue regions without direct transcriptomic measurements, offering information for extending reconstruction beyond sequenced spots[8, 9, 16]. However, histological morphology does not directly measure gene expression, making it important to integrate morphological information with observed spatial transcriptomic profiles and reference single-cell expression data. Such integration offers a promising strategy for reconstructing cell-resolved transcriptomes that are consistent with tissue morphology and measured gene expression across whole tissue sections.

A growing number of computational methods have been developed to improve the spatial resolution of transcriptomic measurements. Methods such as CytoSPACE[12], Tangram[13], and SpatialScope[14] have advanced the mapping of single-cell expression profiles to spatial locations and the reconstruction of cell-level transcriptomes from spot-level measurements. More recently, histology-informed approaches, including STIE[8], iStar[16], Spotiphy[15], Thor[17], and PanoSpace[9], have further expanded these capabilities through cell-level reconstruction, super-resolution expression prediction, and whole-slide analysis. Despite these advances, several challenges remain. First, accurate recovery of spot-level cell-type composition does not necessarily ensure that cell identities are correctly assigned to individual spatial locations, particularly in regions containing mixed cell populations. Second, agreement between reconstructed and observed gene-expression profiles does not guarantee preservation of cell-to-cell transcriptional heterogeneity or spatial gene-expression structure. Third, extending reconstruction to unmeasured regions remains challenging because these cells lack direct transcriptomic measurements, requiring inference from measured expression, reference profiles, and morphological and spatial information. Addressing these challenges requires integrating complementary sources of information to achieve accurate cell-type assignment, preserve cell-specific transcriptional variation, and reconstruct spatially coherent gene-expression patterns across both measured and unmeasured tissue regions.

Here, we develop MorEST (Morphology-Enhanced whole-slide reconstruction of cell-resolved Spatial Transcriptomes), a computational framework that integrates low-resolution spatial transcriptomics, matched H&E images, and reference scRNA-seq data to reconstruct cell-resolved transcriptomes across whole tissue sections. MorEST first segments nuclei across the whole-slide histology image to establish cell-level spatial coordinates and extracts multi-scale morphological features that capture nuclear structure, local cellular context and broader tissue architecture. It then uses a two-stage reconstruction strategy: within sequenced spots, it combines spot-level expression with spatial–morphological information to identify cell types and maps individual reference-cell profiles to spatially localized cells while constraining their aggregate expression to the observed spot measurements; across the whole tissue section, it transfers the measured-region labels and fully covered-cell expression anchors to complete cell-type and gene-expression profiles for partially covered and unmeasured cells. This design preserves transcriptional variation among cells of the same type and produces an atlas co-registered with the histology image. We evaluate MorEST using Visium-like simulations derived from breast and ovarian cancer Xenium datasets with cell-level ground truth, paired Visium–Xenium sections from breast and colorectal cancers, and applications to normal prostate and prostate cancer tissues. These analyses assess cell-type composition and localization, cell-level expression reconstruction, preservation of transcriptional heterogeneity and genome-wide spatial expression structure, as well as the utility of the reconstructed atlas for characterizing cellular states and tissue microenvironments.

## Result

### Overview of MorEST

MorEST is designed to reconstruct cell-resolved spatial transcriptomes across whole tissue sections by integrating low-resolution spatial transcriptomics data, such as Visium, matched H&E histology images, and reference scRNA-seq data (Fig. 1).

**Fig 1.**
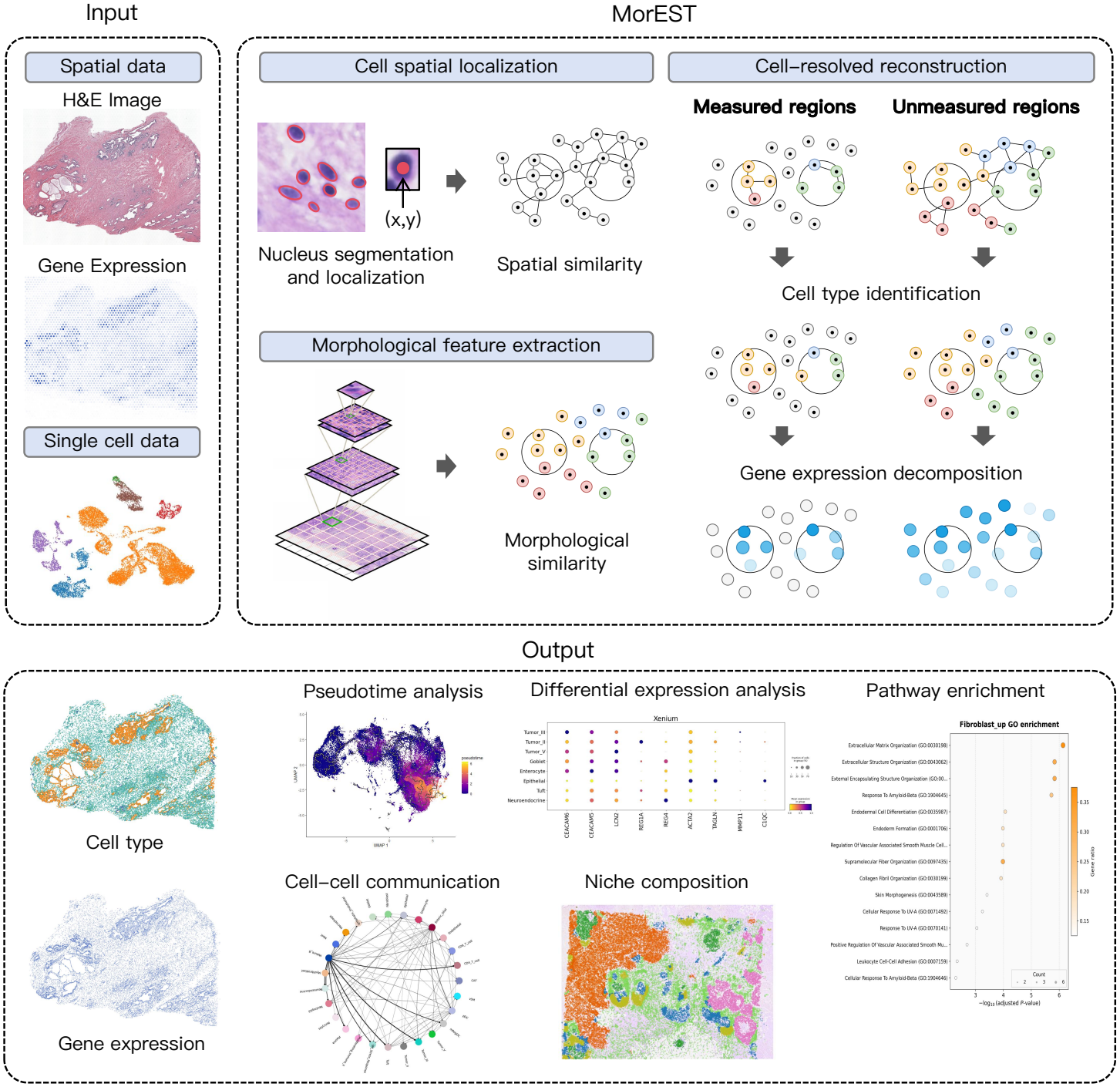
Overview of the MorEST workflow. MorEST integrates low-resolution spatial transcriptomics data, matched H&E histology images, and reference scRNA-seq profiles to reconstruct cell-resolved transcriptomes across whole tissue sections. The workflow consists of three main steps. (1) *Cell spatial localization*: nuclei are segmented from the H&E image to identify individual cell positions, and spatial similarity is characterized based on their locations. (2) *Morphological feature extraction*: multi-scale image features are extracted to characterize cell morphology and local tissue context, providing morphological similarity information among cells. (3) *Cell-resolved reconstruction*: MorEST integrates spot-level expression, reference scRNA-seq profiles, and spatial and morphological similarities to identify cell types and reconstruct cell-specific gene-expression profiles in measured regions, while extending cell-type and gene-expression prediction to unmeasured regions. The resulting atlas provides cell-type annotations and reconstructed gene-expression profiles across the whole tissue section, supporting downstream analyses including pseudotime analysis, differential expression, pathway enrichment, cell–cell communication, and cellular niche analysis.

Visium provides spot-level gene-expression measurements that constrain the aggregated expression of cells within each spot, while H&E images provide cell locations, morphological features, and spatial tissue context. Reference scRNA-seq data provide cell-level expression profiles for reconstructing individual cells. By integrating these complementary sources of information, MorEST infers cell types and reconstructs cell-specific gene-expression profiles within sequenced spots, and extends the reconstruction to cells in unmeasured regions.

The MorEST workflow consists of three main steps. (1) *Cell spatial localization*. Nuclei are segmented from the H&E image to identify individual cell locations. Spatial relationships among cells are then characterized based on their positions, providing spatial similarity information for downstream reconstruction. Cells located within sequenced spots are also associated with their corresponding spot-level measurements, linking transcriptomic data to individual cell locations. (2) *Morphological feature extraction*. Multi-scale image features are extracted for each cell to capture nuclear morphology, surrounding image characteristics, and local tissue context. Cells are subsequently grouped according to their morphological features, providing morphological similarity information for downstream reconstruction. (3) *Cell-resolved transcriptome reconstruction*. Within measured regions, MorEST integrates spot-level expression, reference scRNA-seq profiles, and spatial and morphological similarities to infer cell types and reconstruct cell-specific gene-expression profiles. Reference cells are mapped to individual cells within each spot, with the aggregated reconstructed expression constrained to remain close to the observed spot-level measurements. For cells in unmeasured regions, where direct transcriptomic measurements are unavailable, MorEST infers cell types using spatial and morphological information and predicts their expression profiles using information from nearby reconstructed cells of the same inferred type.

The resulting atlas provides the spatial location, inferred cell type, and reconstructed gene-expression profile of each cell across measured and unmeasured regions. This whole-slide representation supports downstream analyses of cellular heterogeneity and tissue organization, including differential expression, spatial trajectories, cell–cell communication, and cellular niche analysis.

### MorEST achieves robust single-cell reconstruction under Visium-like simulations

To systematically evaluate MorEST under low-resolution spatial transcriptomics settings, we constructed Visium-like simulation data from three Xenium datasets with single-cell resolution, including two breast cancer samples (B1 and B2) and one ovarian cancer sample (Ova) (Supplementary Note 3.1). For each tissue section, we selected a region of interest as the target spatial region and used the remaining annotated region from the same section as the reference dataset (Supplementary Fig. 1). Within the target region, Visium-like pseudo-spots were generated by aggregating the expression profiles of Xenium cells located within each spot, while the original cell locations, cell types, and expression profiles were retained as ground truth. We then applied MorEST and the comparison methods to the simulated spot-level data and assessed how well their reconstructed results recovered the original Xenium cell-level information (Fig. 2a; Supplementary Note 3.2). This design allowed us to directly evaluate the methods in terms of spot-level cell-type composition, single-cell cell-type assignment, and single-cell gene-expression reconstruction.

**Fig 2.**
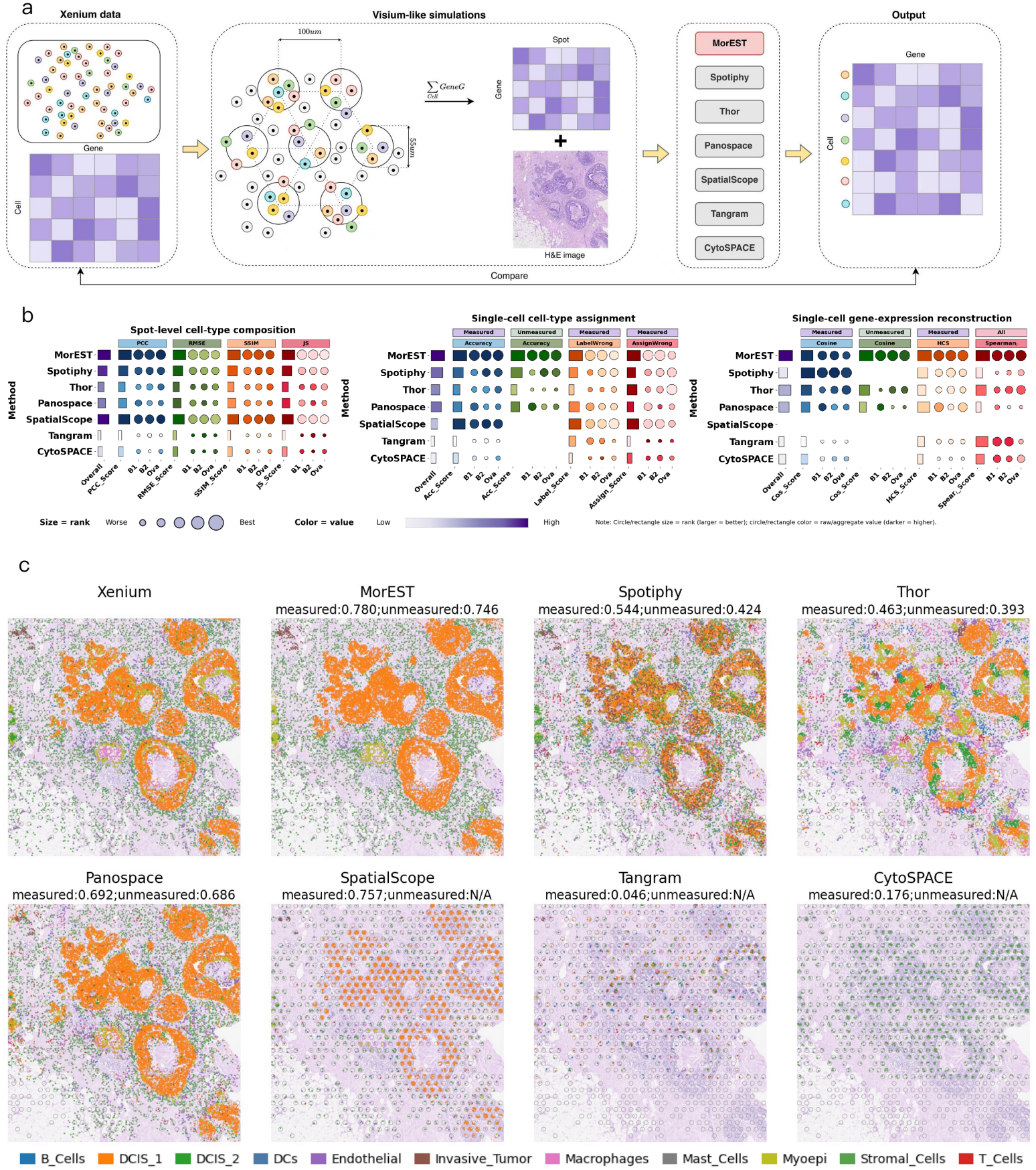
Evaluation of MorEST using Visium-like simulated spatial transcriptomics data. **a**, Schematic of the simulation and evaluation workflow. Visium-like pseudo-spots were generated by aggregating single-cell Xenium expression profiles within predefined spot regions. The original cell locations, cell-type annotations, and expression profiles were retained as ground truth. MorEST and the comparison methods were evaluated for their ability to recover cell-resolved spatial information from the simulated spot-level data. **b**, Quantitative comparison of spot-level cell-type composition, single-cell cell-type assignment, and single-cell gene-expression reconstruction across two breast cancer datasets (B1 and B2) and one ovarian cancer dataset (Ova). Cell-type composition was evaluated using PCC, RMSE, SSIM, and JS; cell-type assignment was assessed using accuracy and assignment-error metrics; and gene-expression reconstruction was evaluated using cosine similarity, HCS, and Spearman_*I*_. Symbol size indicates the performance ranking, with larger symbols corresponding to better rankings, whereas color intensity represents the metric value. Lower values indicate better performance for RMSE, JS, and assignment-error metrics. **c**, Representative spatial maps of reconstructed cell types in the B1 simulation, compared with the original Xenium cell-type distribution. Values above each reconstructed map indicate single-cell cell-type assignment accuracy in measured and unmeasured regions, respectively, where available.

For cell-type assignment, we first evaluated the recovery of spot-level cell-type composition using the Pearson correlation coefficient (PCC), root mean squared error (RMSE), structural similarity index (SSIM), and Jensen–Shannon divergence (JS) (Methods). MorEST showed strong overall performance across these complementary metrics, indicating good agreement with the ground-truth cell-type composition and its spatial distribution (Fig. 2b). We further evaluated the accuracy of assigning cell types to individual cell locations in measured and unmeasured regions. MorEST achieved the highest overall assignment accuracy in measured regions and also showed strong performance in unmeasured regions, where several comparison methods did not provide predictions (Fig. 2b). Consistent with these quantitative results, representative spatial maps showed that MorEST closely reproduced the ground-truth cell-type distributions in tumour, stromal, and locally mixed regions, with relatively clear boundaries and continuous spatial patterns (Fig. 2c; Supplementary Figs. 2 and 3). By comparison, Spotiphy and Thor showed more pronounced local mixing or fragmentation in representative regions.

**Fig 3.**
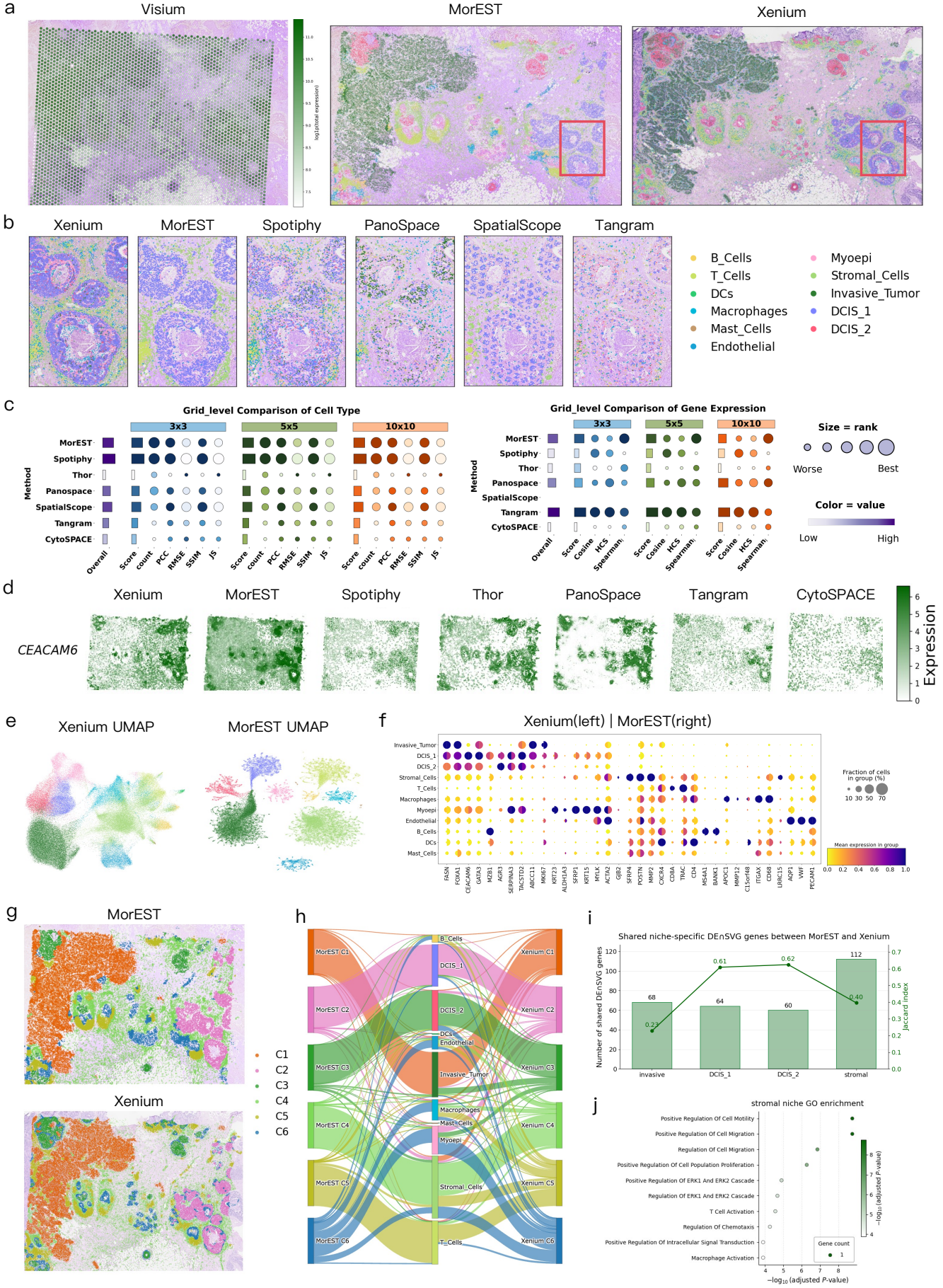
Cross-platform evaluation of MorEST in paired breast cancer sections. **a**, Whole-section spot-level Visium data and cell-type maps reconstructed by MorEST, together with the paired Xenium section, with representative regions selected for detailed comparison. **b**, Cell-type distributions in representative local regions reconstructed by MorEST and comparison methods, with the paired Xenium data shown as a cell-resolved reference. **c**, Multi-resolution grid-based quantitative comparison of MorEST and competing methods for cell-type composition and gene-expression reconstruction using 3 *×* 3, 5 *×* 5, and 10 *×* 10 spatial grids. Symbol size indicates performance ranking, with larger symbols representing better rankings, whereas color intensity represents the metric value. Lower values indicate better performance for RMSE and JS. **d**, Spatial expression patterns of the representative breast cancer marker gene *CEACAM6* in Xenium and the reconstructions generated by MorEST and comparison methods. **e**, UMAP representations of cell-level expression profiles from Xenium and MorEST, showing major cellular populations. **f**, Dot plots showing representative marker-gene expression patterns across cell types in Xenium and MorEST. Dot size indicates the fraction of cells expressing each gene, and color represents mean expression. **g**, Spatial distributions of cellular niches independently identified in the MorEST reconstruction and Xenium data. **h**, Sankey diagram showing the relationships among MorEST niches, their constituent cell types, and Xenium niches. The left, middle, and right columns represent MorEST niches, cell types, and Xenium niches, respectively, with link widths reflecting their cellular composition. **i**, Comparison of shared niche-specific DEG–SVG genes between MorEST and Xenium across four matched niches. Bars indicate the number of shared genes, and the line represents the corresponding Jaccard index. **j**, GO biological process enrichment analysis of shared DEG–SVG genes in the matched stromal niche.

We further examined single-cell cell-type assignment errors according to whether the spot-level cell-type composition was correctly recovered (Methods). The *label wrong* metric counts incorrectly assigned cells in spots with incorrect cell-type composition, whereas *assign wrong* counts incorrectly assigned cells in spots where the composition was correctly recovered. The latter therefore helps distinguish within-spot cell-type allocation errors from errors associated with incorrect spot-level composition. MorEST consistently showed low *assign wrong* values (Fig. 2b), indicating fewer mismatches between inferred cell identities and their spatial locations. In comparison, several methods achieved reasonable spot-level composition recovery but showed larger errors in assigning these cell types to individual cells. This result is consistent with the use of morphological information in MorEST, which provides additional constraints for within-spot cell-type allocation, particularly in regions containing spatially mixed cell populations.

For single-cell gene-expression reconstruction, we evaluated both expression-profile agreement and the preservation of cell-level and spatial expression patterns (Methods). In measured regions, MorEST achieved the second-highest cosine similarity, following Spotiphy (Fig. 2b). Among the methods evaluated for gene-expression reconstruction in unmeasured regions, MorEST achieved the highest cosine similarity. However, high expression similarity alone does not necessarily imply preservation of cell-to-cell transcriptional variation. We therefore evaluated the heterogeneity consistency score (HCS) in measured regions to assess the preservation of expression variability among cells of the same type within individual spots. MorEST achieved substantially higher HCS than Spotiphy, Thor, and PanoSpace, indicating better preservation of within-spot transcriptional heterogeneity. We further used the spatial structure consistency score (Spearman_I) to assess the preservation of relative spatial autocorrelation patterns of marker genes. MorEST achieved the strongest overall performance on this metric, indicating closer agreement with the ground-truth spatial expression structure. Representative marker-gene maps further showed that MorEST preserved major expression-enriched regions, local gradients, and spatial changes near tissue boundaries, whereas several baseline methods showed weaker or more diffuse patterns (Supplementary Figs. 4–6). Together, these results indicate that MorEST achieves a favorable balance between expression-profile agreement, cell-level heterogeneity, and spatial expression structure.

**Fig 4.**
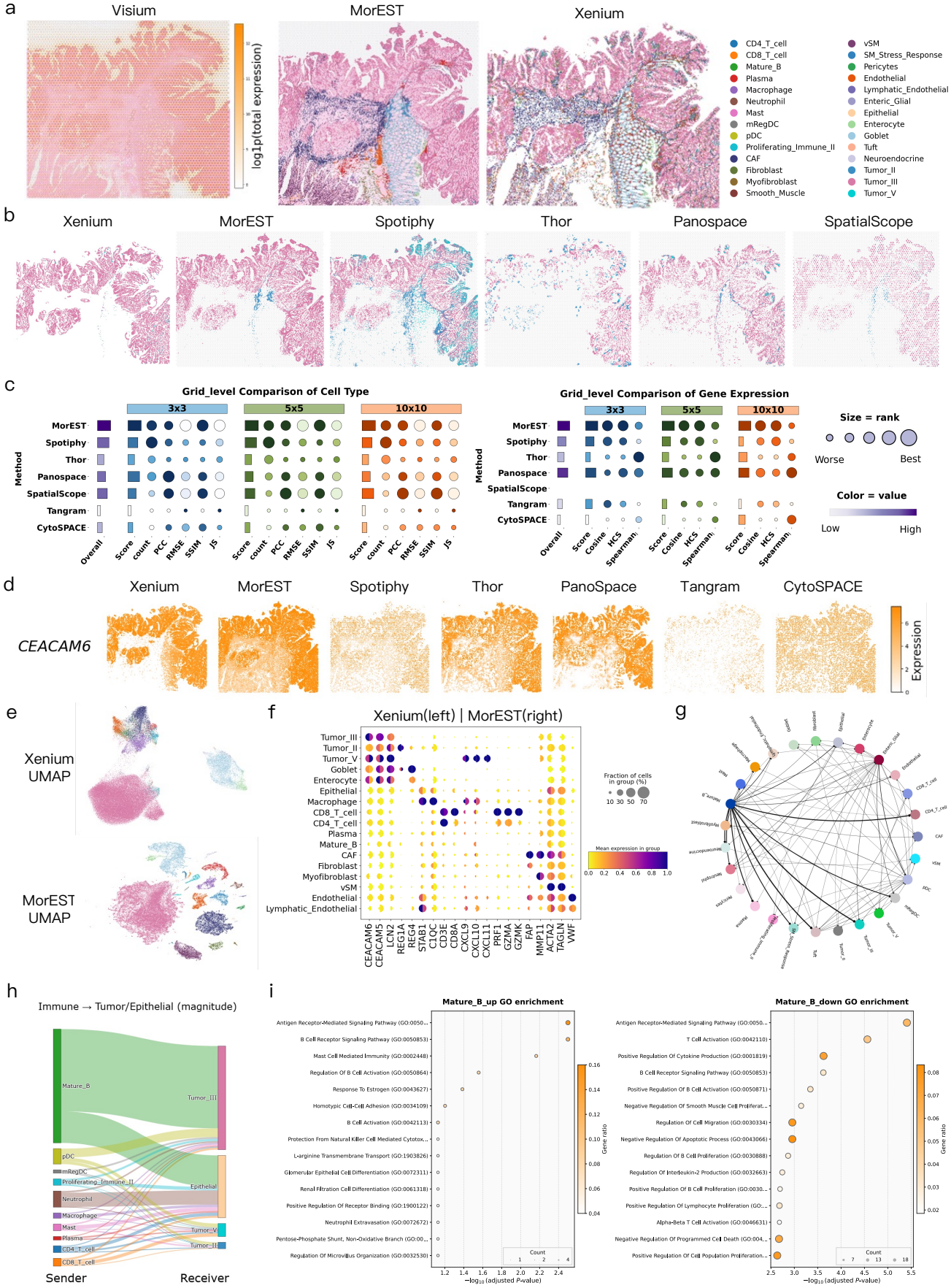
Cross-platform evaluation and spatial cell–cell communication analysis of MorEST in paired colorectal cancer sections. **a**, Whole-section spot-level expression map from Visium and cell-type maps reconstructed by MorEST, together with the paired Xenium section. **b**, Spatial distributions of three tumour subtypes (Tumor_II, Tumor_III, and Tumor_V) reconstructed by MorEST and comparison methods, with the corresponding Xenium distributions shown for comparison. **c**, Multi-resolution grid-based quantitative comparison of MorEST and competing methods for cell-type composition and gene-expression reconstruction using 3 *×* 3, 5 *×* 5, and 10 *×* 10 spatial grids. Symbol size indicates performance ranking, with larger symbols representing better rankings, whereas color intensity represents the metric value. Lower values indicate better performance for RMSE and JS. **d**, Spatial expression patterns of the representative colorectal cancer-associated gene *CEACAM6* in Xenium and the reconstructions generated by MorEST and comparison methods. **e**, UMAP representations of cell-level expression profiles from Xenium and MorEST, showing major cellular populations and their transcriptional organization. **f**, Dot plots showing representative marker-gene expression patterns across cell types in Xenium and MorEST. Dot size indicates the fraction of cells expressing each gene, and color represents mean expression. **g**, NCEM-based sender–receiver type-coupling network inferred from the MorEST-reconstructed atlas. Edge widths represent coupling strengths, calculated as the L1 norms of the corresponding gene-level effect estimates. **h**, Sender–receiver associations between immune populations and tumour or epithelial populations inferred by NCEM. **i**, GO enrichment analyses of genes with positive and negative estimated NCEM effects for the Mature_B*→*Tumor_III relationship.

We further evaluated the robustness of MorEST across different reference atlas sizes and spot diameters (Supplementary Note 3.3; Supplementary Figs. 7–9 and 10). MorEST maintained strong cell-type assignment performance across the examined settings, including those with fewer reference cells or larger spot diameters.

### MorEST reconstructs cell-resolved expression and spatial niches in paired breast cancer sections

Here we evaluated MorEST using a paired-section breast cancer dataset, in which adjacent tissue sections from the same sample were profiled by Visium and Xenium, respectively (Fig. 3a; Supplementary Note 4.1.1). Because the two platforms measured different tissue sections and therefore different sets of cells, direct one-to-one comparison at single-cell resolution was not possible. We therefore evaluated the reconstructed maps by comparing their spatial organization with the paired Xenium data at both whole-section and local scales.

For cell-type reconstruction, whole-section and representative local-region comparisons showed that MorEST closely reproduced the major cell-type distributions and local tissue organization observed in Xenium (Fig. 3a,b; Supplementary Fig. 11). In particular, MorEST preserved relatively clear tumour boundaries and continuous cell-type patterns in locally mixed regions. Although Spotiphy recovered similar large-scale patterns, its reconstructions showed more fragmented cellular distributions and less clearly defined tumour boundaries in several local regions, including ROI1 and ROI3. Other comparison methods exhibited varying differences in boundary definition and local spatial organization. To further quantify these observations, we used a local aggregation-based evaluation framework in which the reconstructed maps and paired Xenium data were divided into matched 3 × 3, 5 × 5, and 10 × 10 spatial grids (Supplementary Fig. 12). This multi-resolution design allowed cell-type composition to be compared at matched local scales while reducing sensitivity to small spatial offsets between adjacent sections. Across the examined grid resolutions, MorEST showed strong overall agreement with Xenium and performed comparably to Spotiphy, with generally favorable results in PCC, RMSE, SSIM, and JS relative to the remaining methods (Fig. 3c; Supplementary Fig. 13).

For gene-expression reconstruction, we first examined the spatial expression patterns of representative breast cancer marker genes, including *FASN, MZB1, CEACAM6, TACSTD2*, and *ABCC11*, which are associated with invasive tumour, DCIS-related, and tumour epithelial expression patterns in the original breast cancer study[18] (Fig. 3d; Supplementary Fig. 14). MorEST more closely reproduced the major expression-enriched regions and their spatial organization observed in Xenium, including the localized expression pattern of *CEACAM6*. In comparison, the other methods showed varying spatial discrepancies, with Spotiphy producing more diffuse local patterns, Thor and PanoSpace showing less continuous or clearly defined expression domains in some regions, and Tangram and CytoSPACE exhibiting weaker or sparser expression signals. We then quantitatively evaluated gene-expression reconstruction across multiple grid resolutions. MorEST showed its clearest advantage in Spearman_*I*_, indicating better preservation of the relative spatial autocorrelation patterns of marker genes (Fig. 3c; Supplementary Figs. 13 and 15). Although Tangram achieved higher cosine similarity and HCS in several settings, its reconstructed marker-gene maps showed sparser expression signals and less clearly reproduced some of the spatial enrichment patterns observed in Xenium (Supplementary Fig. 14). These results highlight that expression similarity and heterogeneity metrics alone may not fully capture the preservation of spatial gene-expression patterns, underscoring the importance of evaluating spatial structure alongside these measures.

We next examined whether the reconstructed cell-level expression profiles preserved the major transcriptional organization observed in Xenium. Using the the same preprocessing and dimensionality-reduction workflow, UMAP analyses of MorEST and Xenium both distinguished major malignant epithelial, stromal, and immune populations, including the DCIS_1, DCIS_2, and invasive tumour states (Fig. 3e). Consistent with these population-level patterns, representative marker genes for tumour, myoepithelial, stromal, immune, macrophage, and endothelial populations showed similar cell-type-specific expression patterns in the MorEST reconstruction and Xenium data (Fig. 3f). Together, these results support the preservation of major cell-type transcriptional identities in the reconstructed atlas.

We further examined whether MorEST preserved continuous transcriptional variation among epithelial tumour states beyond their discrete cell-type annotations. Pseudotime analysis of DCIS_1, DCIS_2, and invasive tumour cells revealed broadly comparable patterns of inferred transcriptional variation in the MorEST reconstruction and Xenium data (Supplementary Fig. 16). When the inferred pseudotime values were projected back onto the corresponding tissue sections, MorEST showed broadly similar spatial patterns of pseudotime-associated variation to those observed in Xenium. These results suggest that MorEST preserves continuous transcriptional differences among tumour-associated epithelial states together with their spatial organization.

We next asked whether MorEST could preserve higher-order spatial organization beyond individual cell types and gene-expression patterns. Spatial niche analysis is particularly informative in this setting because it captures how different cell populations are organized together within local tissue microenvironments, providing information that cannot be obtained from global cell-type abundance alone[19–21]. We independently identified six cellular niches in the MorEST reconstruction and Xenium data and then matched them based on their cell-type composition and spatial distribution (Fig. 3g; Supplementary Note 4.1.2). Four major niches showed interpretable correspondence between the two datasets, representing invasive tumour, DCIS_1, DCIS_2, and stromal microenvironments (Fig. 3h). These matched niches exhibited broadly similar spatial distributions and cellular compositions. To further assess their molecular consistency, we independently identified niche-specific differentially expressed genes (DEGs) in the two datasets and compared the overlap of top-ranked genes within each matched niche. Shared top-ranked DEGs were identified across all four niches over the examined gene-set sizes (Supplementary Fig. 17), providing additional evidence of correspondence between their niche-specific molecular signatures.

Building on this differential expression analysis, we further examined whether MorEST preserved spatially organized molecular variation within the matched niches. For each niche, we separately identified within-niche spatially variable genes (SVGs) in Xenium and MorEST and intersected them with the corresponding niche-specific DEGs. Comparison of the resulting DEG–SVG gene sets between MorEST and Xenium revealed shared genes across all four matched niches, with the highest Jaccard similarities observed in the two DCIS niches (Fig. 3i; Supplementary Note 4.1.3). GO and KEGG enrichment analyses of these shared genes further identified biological programs associated with the corresponding niches (Supplementary Note 4.1.4). In the stromal niche, shared genes were enriched for processes related to cell migration and chemotaxis (Fig. 3j), together with pathways involving focal adhesion and PD-L1/PD-1 checkpoint signaling (Supplementary Fig. 18), consistent with stromal remodeling and potential stromal–immune interactions[19, 22, 23]. Across the DCIS_1 and DCIS_2 niches, enrichment analyses highlighted epithelial differentiation, intermediate filament organization, cell-junction organization, and estrogen-related signaling, consistent with ductal epithelial structure and tumour-associated programs[22, 24] (Supplementary Fig. 18). The invasive niche showed weaker overall enrichment but retained terms related to cell adhesion, proliferation, and cancer-associated signaling (Supplementary Fig. 18). Together, these analyses indicate that MorEST recovers not only the cellular organization and molecular signatures of spatial niches but also shared niche-associated genes with spatially structured expression and biologically interpretable functions.

### MorEST supports spatial cell–cell communication analysis in paired colorectal cancer sections

We next evaluated MorEST using a paired-section colorectal cancer dataset, in which adjacent tissue sections from the same sample were profiled by Visium and Xenium, respectively (Fig. 4a; Supplementary Note 4.2.1). As in the breast cancer analysis, direct one-to-one comparison at single-cell resolution was not possible because the two platforms measured different tissue sections. We therefore used the same multi-resolution grid-based framework to compare the reconstructed maps with the paired Xenium data at matched local scales. Compared with the breast cancer dataset, the colorectal cancer reference contained more annotated cell types and a more complex mixture of tumour, epithelial, immune, and stromal populations, providing a challenging setting for evaluating the reconstruction of tissue organization and cell-type spatial patterns.

For cell-type reconstruction, MorEST closely reproduced the overall spatial organization of the colorectal cancer tissue observed in Xenium (Fig. 4a). Further comparisons of the four major cellular compartments—tumour, immune, stromal, and epithelial—showed that MorEST preserved their major spatial distributions, whereas several competing methods exhibited more diffuse or incomplete reconstruction patterns (Supplementary Fig. 19). At a finer level, we examined the spatial distributions of three tumour subtypes (Tumor_II, Tumor_III, and Tumor_V; Fig. 4b) and additional representative cell types, including Plasma, Enterocyte, and Neuroendocrine cells (Supplementary Fig. 20). Across these comparisons, MorEST more closely reproduced the spatial patterns observed in Xenium, whereas Spotiphy showed more extensive or diffuse distributions for some tumour and plasma-cell populations, Thor exhibited weaker or more fragmented patterns for selected cell types, and PanoSpace showed less clearly defined Enterocyte distributions. Consistent with these spatial observations, multi-resolution grid-based evaluation showed that MorEST achieved the highest overall score for cell-type composition reconstruction, with strong performance across PCC, RMSE, SSIM, and JS at different grid resolutions (Fig. 4c; Supplementary Fig. 21).

For gene-expression reconstruction, we examined the spatial patterns of representative colorectal cancer-associated genes, including the tumour epithelial markers *CEACAM6* [25], *CEACAM5* [26], *LCN2* [27], and *REG4* [28, 29], together with the stromal-associated marker *FAP* [30] (Fig. 4d; Supplementary Fig. 22). MorEST more closely reproduced the major expression-enriched regions and their spatial organization observed in Xenium, whereas several competing methods showed weaker, more diffuse, or spatially incomplete expression patterns. We further quantified gene-expression reconstruction across three grid resolutions. MorEST achieved the highest overall score among the comparison methods, with leading performance in cosine similarity and HCS and competitive results in Spearman_*I*_ (Fig. 4c; Supplementary Figs. 21 and 23). Although some methods performed better on individual metrics at certain grid resolutions, MorEST showed the strongest overall performance across complementary measures of expression similarity, local heterogeneity, and spatial structure.

We next evaluated the biological consistency of the reconstructed cell-level expression profiles by comparing their transcriptional organization with that of the paired Xenium data. Using the same preprocessing and dimensionality-reduction workflow, MorEST and Xenium showed broadly similar organization of major cell populations in UMAP space, including the separation of tumour-associated states from non-malignant epithelial populations (Fig. 4e). A focused analysis of epithelial and tumour-related populations further revealed corresponding transcriptional groupings of Tumor_II, Tumor_III, Tumor_V, and non-malignant epithelial lineages in both datasets (Supplementary Fig. 24). This consistency was further supported by representative marker genes, which exhibited similar cell-type-specific expression patterns between MorEST and Xenium across tumour, epithelial, stromal, and immune populations (Fig. 4f; Supplementary Fig. 25). Together, these similarities support the biological plausibility of the cellular states reconstructed by MorEST.

Having established that MorEST preserved major cell types and transcriptional states, we next examined whether the reconstructed atlas could support downstream spatial cell–cell communication analysis. We applied NCEM[31] to model directional associations between neighbouring cell populations and receiver-cell gene expression. Significant gene-level effects were summarized into sender–receiver coupling strengths to characterize the overall interaction landscape. The resulting network revealed heterogeneous associations among immune, epithelial, stromal, and vascular populations (Fig. 4g). Mature_B showed the strongest overall sender effect, while Enteric_Glial and stromal populations, including Fibroblast and Myofibroblast, also exhibited prominent outgoing effects. On the receiver side, Tumor_III showed the strongest overall effect (Supplementary Fig. 26). Further examination of sender–receiver relationships revealed prominent associations between immune senders and tumour or epithelial receivers, particularly Mature_B→Tumor_III (Fig. 4h; Supplementary Fig. 26). We also selected Fibroblast→Tumor_V (Supplementary Fig. 27) to further investigate tumour–stroma associations in the subsequent gene-level analysis.

To characterize the molecular patterns underlying these inferred dependencies, we examined genes with positive and negative NCEM effects and performed functional enrichment analyses. For the Mature_B→Tumor_III relationship, genes with positive estimated effects were enriched for antigen receptor-mediated and B cell receptor-related processes, whereas those with negative effects were associated with T cell activation, cytokine regulation, cell adhesion, and other immune-related processes (Fig. 4i; Supplementary Figs. 28 and 29). These associations are broadly consistent with previous studies highlighting the importance of B-cell-rich microenvironments and local immune organization in colorectal cancer[32, 33]. A parallel analysis of the Fibroblast→Tumor_V relationship identified positive-effect genes associated with epithelial and endothelial proliferation, migration, and angiogenesis, whereas negative-effect genes were enriched for processes involving cell migration, extracellular matrix organization, and inflammatory signaling (Supplementary Figs. 30 and 31). These patterns are consistent with the broader involvement of fibroblast-rich stromal environments in colorectal cancer progression and microenvironmental remodeling[30, 34]. Together, these analyses illustrate how MorEST-reconstructed cell-resolved profiles can support the identification of spatially structured tumour–immune and tumour–stroma associations and their associated transcriptional programs.

### MorEST enables cell-resolved reconstruction of cellular states and spatial microenvironments in prostate tissues

We next applied MorEST to spatial transcriptomics data from normal prostate and prostate cancer tissues to evaluate its reconstruction in real tissue settings without cell-level ground truth (Supplementary Note 5.1). We first examined major cell-type reconstruction at both whole-section and local-region levels. In both samples, MorEST produced spatially coherent cell-type maps that followed the major tissue structures visible in the matched H&E images and maintained clear local organization in representative regions (Fig. 5a; Supplementary Figs. 32 and 33). In the normal prostate, epithelial populations were mainly distributed along glandular structures and surrounded by stromal components, with smaller immune and endothelial populations, consistent with the established organization of prostate tissue[35, 36]. Representative regions showed relatively clear epithelial–stromal boundaries and continuous gland-associated organization. In the prostate cancer sample, MorEST reconstructed an extensive tumour epithelial compartment interspersed with stromal regions and locally distributed endothelial and immune populations[35, 37, 38]. The tumour sample also showed a larger epithelial fraction and a smaller stromal fraction than the normal sample (Supplementary Fig. 34). Compared with MorEST, PanoSpace showed greater local mixing in several representative regions, Thor produced more discrete or block-like patterns, and Spotiphy showed more diffuse or fragmented cell-type distributions, whereas SpatialScope, Tangram, and CytoSPACE generally captured the broad tissue organization but showed more limited local variation (Supplementary Figs. 32 and 33). These qualitative comparisons indicate that MorEST can represent broad tissue organization while retaining local variation in reconstructed cell-type distributions.

**Fig 5.**
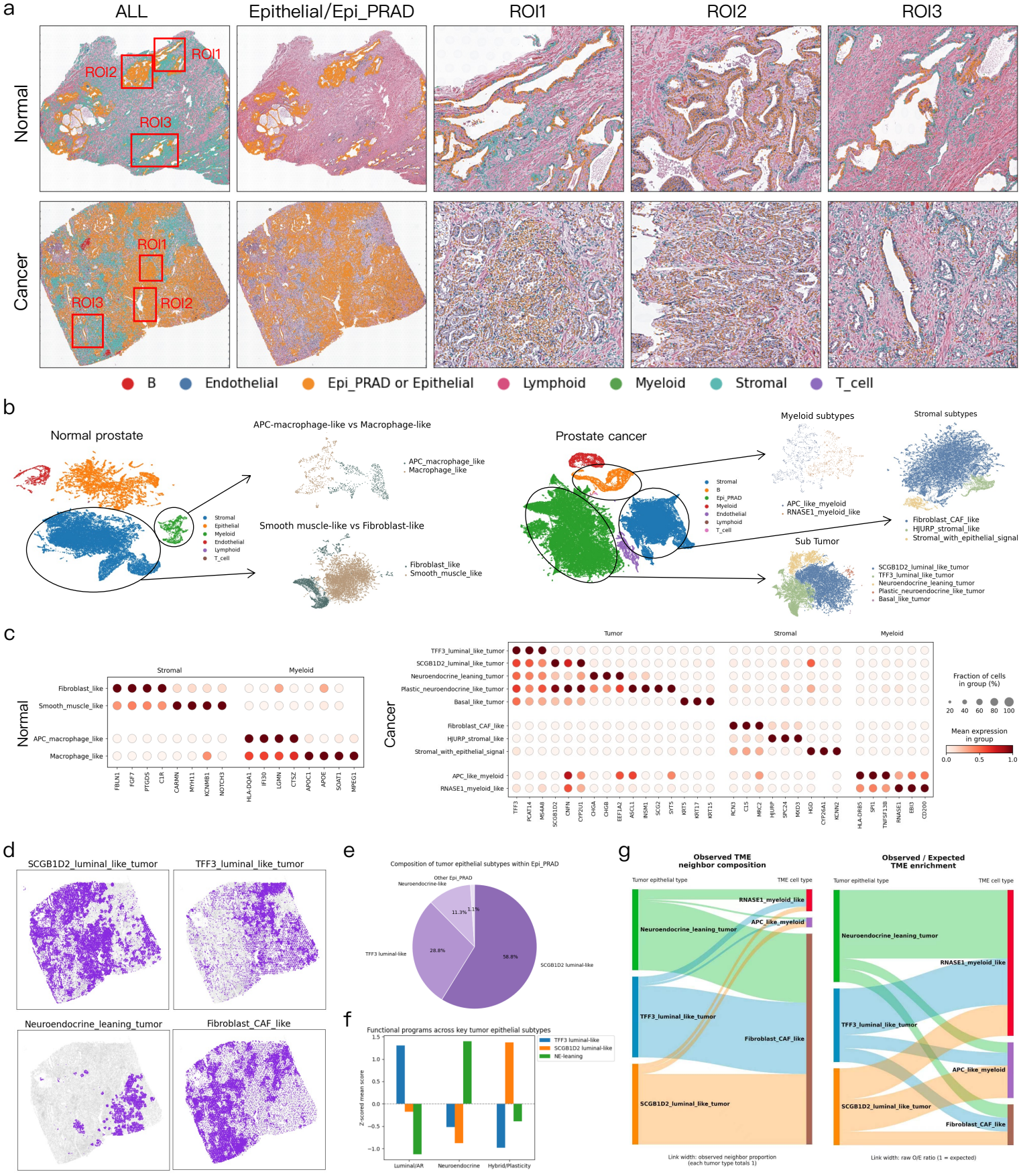
Cell-resolved reconstruction and spatial microenvironment analysis of normal and prostate cancer tissues using MorEST. **a**, Whole-section cell-type maps of normal prostate and prostate cancer tissues reconstructed by MorEST, with representative regions of interest shown at higher magnification over the corresponding H&E images. **b**, UMAP representations of major cellular populations and refined subtypes obtained by reclustering selected stromal, myeloid, and tumour epithelial populations in the normal and prostate cancer samples. **c**, Dot plots showing representative subtype-associated marker-gene expression patterns in the reconstructed normal and prostate cancer tissues. Dot size indicates the fraction of cells expressing each gene, and color represents the scaled mean expression level. **d**, Spatial distributions of three major tumour epithelial states and CAF-like fibroblasts in the prostate cancer sample. **e**, Relative composition of tumour epithelial states in the reconstructed prostate cancer tissue. **f**, Transcriptional program scores for the three major tumour epithelial states, showing Z-scored mean scores for Luminal/AR, Neuroendocrine, and Hybrid/Plasticity programs. **g**, Observed neighbourhood composition and relative enrichment of selected TME populations around the three major tumour epithelial states. The left panel shows the observed proportions of CAF-like fibroblasts, APC-like myeloid cells, and RNASE1-myeloid-like cells among the selected neighbouring TME populations. The right panel shows their observed-to-expected enrichment relative to background abundance. Link widths represent observed proportions and enrichment ratios, respectively, with a ratio of 1 indicating the expected level.

We next examined whether the reconstructed gene-expression patterns were consistent with the original spot-level Visium profiles, using representative marker genes with established biological relevance in prostate tissue (Supplementary Figs. 35 and 36). For the luminal epithelial markers *KLK3* and *KLK2* [38, 39], MorEST reproduced the broad expression domains observed in Visium while retaining local variation. In the tumour sample, the tumour-associated marker *AMACR*[39] showed a spatial distribution broadly corresponding to its Visium expression pattern. The club-like markers *MMP7* and *PIGR*[39], together with *KRT7*, which has been associated with a distinct KRT7-high epithelial state[40], exhibited more spatially restricted expression patterns in MorEST, whereas Thor and PanoSpace showed broader signals in several corresponding regions. MorEST also recovered localized expression of the neuroendocrine-associated marker *CHGA*[41] and the stromal-associated spatial distribution of *COL1A1* [38]. These observations support the consistency of the reconstructed expression patterns with the original spatial profiles and provide a basis for exploring refined transcriptional states within the reconstructed cell populations.

Building on these reconstructed expression profiles, we next examined whether MorEST could support finer characterization of cellular states beyond broad cell-type annotations. Selected stromal, myeloid, and tumour epithelial populations were separately reclustered and visualized using UMAP (Fig. 5b). Differential expression analysis guided subtype annotation, with representative marker-expression patterns shown in Fig. 5c and Supplementary Fig. 37. In the normal prostate, stromal cells separated into fibroblast-like and smooth-muscle-like states, whereas myeloid cells were resolved into APC-macrophage-like and macrophage-like states[35, 36]. In the prostate cancer sample, tumour epithelial cells were divided into two major luminal-like states, SCGB1D2-luminal-like and TFF3-luminal-like, together with basal-like, neuroendocrine-leaning, and plastic-neuroendocrine-like states, reflecting epithelial heterogeneity described in previous prostate cancer studies[37]. Additional stromal and myeloid populations were characterized, including CAF-like fibroblasts, APC-like myeloid cells, and RNASE1-myeloid-like cells[35, 42]. These reconstructed expression profiles thus supported the identification of refined transcriptional states within the major cellular compartments.

We next examined the spatial organization of these refined states. In the normal prostate, epithelial populations formed relatively continuous gland-associated regions surrounded by smooth-muscle-like and fibroblast-like stromal populations (Supplementary Fig. 38), consistent with the known organization of normal prostate tissue[35, 36]. Neighbourhood composition analysis showed frequent epithelial–epithelial and smooth-muscle–smooth-muscle adjacency, together with a substantial contribution of smooth-muscle-like cells to fibroblast-like neighbourhoods (Supplementary Fig. 39). In the prostate cancer sample, the SCGB1D2-luminal-like and TFF3-luminal-like states occupied broad but partially distinct regions, whereas the neuroendocrine-leaning state exhibited a more focal distribution. CAF-like fibroblasts were widely distributed throughout the reconstructed tumour section, forming a prominent stromal background (Fig. 5d).

Among the major tumour epithelial states, the SCGB1D2-luminal-like population was the most abundant, followed by the TFF3-luminal-like and neuroendocrine-leaning states (Fig. 5e). We further characterized these states using transcriptional program scores (Fig. 5f). The TFF3-luminal-like state showed the highest Luminal/AR score, the SCGB1D2-luminal-like state showed the highest Hybrid/Plasticity score, and the neuroendocrine-leaning state showed the highest neuroendocrine score. These profiles revealed distinct luminal-, plasticity-, and neuroendocrine-associated transcriptional features among the reconstructed tumour epithelial states.

We finally examined the local microenvironments of these three major tumour epithelial states, focusing on selected tumour microenvironment (TME) populations comprising CAF-like fibroblasts, APC-like myeloid cells, and RNASE1-myeloid-like cells. CAF-like fibroblasts were the predominant population among these selected TME states (Supplementary Fig. 40) and constituted the majority of observed neighbours around all three epithelial states (Fig. 5g; Supplementary Fig. 41). However, after accounting for their high background abundance, CAF-like fibroblasts did not show corresponding relative enrichment in these neighbourhoods (Fig. 5g; Supplementary Fig. 42). Instead, observed-to-expected analysis revealed distinct myeloid associations across the tumour epithelial states. The SCGB1D2-luminal-like state showed the strongest relative enrichment of APC-like myeloid cells, whereas RNASE1-myeloid-like cells were enriched around all three epithelial states, most prominently around the neuroendocrine-leaning state. These results indicate that transcriptionally distinct tumour epithelial states are associated with different local myeloid environments within a shared CAF-rich stromal background.

## Discussion

MorEST provides a morphology-guided framework for reconstructing cell-resolved spatial transcriptomes from low-resolution spatial transcriptomics data. Its central contribution is to integrate three complementary sources of information in a unified whole-slide workflow: H&E images provide cell locations and multi-scale morphology, spot-level measurements constrain aggregate expression in sequenced regions, and reference scRNA-seq data provide individual-cell transcriptional profiles. MorEST first resolves cell types and maps individual reference-cell profiles within sequenced spots, and then transfers the resulting labels and fully covered-cell expression anchors to complete the reconstruction for partially covered and unmeasured cells. This design links local transcriptomic evidence to a continuous, cell-resolved atlas while preserving transcriptional variation among cells of the same type.

Across Visium-like simulations and paired Visium–Xenium benchmarks, MorEST showed strong performance in cell-type localization and gene-expression reconstruction, with particular benefits in preserving within-type heterogeneity and genome-wide spatial expression structure. These results emphasize that cell-level reconstruction should be evaluated not only by global similarity metrics, but also by whether local tissue boundaries, mixed microenvironments, regionally enriched populations and spatial expression patterns are preserved. Applications to normal prostate and prostate cancer further showed that the reconstructed atlas can support downstream biological analyses, including refined state annotation, spatial niche characterization and cell–cell communication analysis.

Despite these findings, several limitations remain. Cross-platform validation relies on paired or adjacent tissue sections rather than fully aligned measurements from the same section, limiting direct cell-level assessment in real tissues. Reconstruction also depends on the quality and biological compatibility of the reference scRNA-seq data and the reliability of nuclear segmentation, while predictions in unmeasured regions are less directly constrained than those within sequenced spots. Future work should focus on uncertainty-aware reconstruction, improved robustness to reference and segmentation errors, better aligned benchmark datasets, and the integration of additional modalities or serial-section data.

## Methods

MorEST reconstructs a whole-slide, cell-resolved transcriptomic atlas from transcriptomic measurements available within sequenced spots. The framework uses a two-stage strategy. First, spot-restricted cell representations are used to identify cell types and decompose spot-level expression within sequenced regions. Second, these measured-region results are transferred to whole-slide cell instances, where morphology-aware spatial inference completes cell-type labels and gene-expression profiles for partially covered and unmeasured cells. This separation allows spot-level observations to be used without treating truncated spot representations as complete-cell measurements.

### Nucleus segmentation

We applied StarDist2D[43] at two complementary levels: to each whole-slide H&E image to establish the non-redundant cell instances used for final reconstruction, and independently to the image crop associated with each Visium spot to obtain local representations aligned with spot-level measurements. Because nuclear boundaries are more reliably delineated than whole-cell boundaries in H&E images, each segmented nucleus was used as a proxy for one cell. Whole-slide segmentation produced *N* non-redundant cell instances 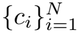, with each cell represented by its nuclear mask *A*_*i*_ and centroid **p**_*i*_ *∈* ℝ^2^. For spot *s*_*j*_ (*j* = 1, …, *J*), cells intersecting its capture area were additionally represented by spot-restricted nuclear instances 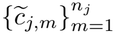, where *n*_*j*_ is the number of such representations and *m* indexes them within the spot. Each spot-restricted instance has a local centroid **p̃**_*j,m*_ and is linked to a whole-slide cell through a mapping *π*. It is treated as a local representation of the same cell rather than as an additional cell. The spot-restricted representations were used for inference from measured spot signals, whereas the whole-slide instances defined the cells in the final tissue-wide reconstruction. We refer to whole-slide cells intersecting at least one sequenced spot as measured cells and to all remaining cells as unmeasured cells.

### Histology feature extraction and morphology representation learning

MorEST derives cell-resolved histological representations from the matched whole-slide H&E image. After image registration and resolution standardization, we used a hierarchical Vision Transformer (h-ViT)[44] to extract multi-scale features from the histology image, using a hierarchical feature extraction strategy similar to that of iStar[16]. Features at finer scales capture nuclear morphology and local cellular structure, whereas features at coarser scales capture neighbouring-cell context and broader tissue architecture. The resulting multi-scale feature maps from the same whole-slide image were evaluated at the whole-slide centroids **p**_*i*_ and at the spot-restricted centroids 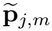 to obtain cell-wise histological feature vectors. Feature vectors extracted at 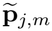 were used for cell-type inference within sequenced spots, whereas those extracted at **p**_*i*_ were used for subsequent whole-slide inference. A fully connected autoencoder was then used to obtain a compact latent representation, followed by *k*-means clustering. The implementation details are reported in Supplementary Methods.

The resulting morphology-cluster labels, denoted by *τ*_*i*_ for whole-slide cells and 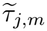 for spot-restricted representations, summarize multi-scale morphological similarity and local tissue context. They are not interpreted as biological cell types; instead, they are used only to construct morphology-aware neighbourhoods in downstream inference.

### Cell-type identification and gene expression decomposition within measured regions

MorEST first identifies cell types and decomposes gene expression for cells within sequenced spots by integrating spot-level transcriptomic measurements, reference scRNA-seq data and spatial–morphological context. These calculations use the spot-restricted cell representations defined above. The resulting labels and expression profiles provide measured-region information that is subsequently transferred to the corresponding whole-slide cells.

#### Cell-type identification

Let 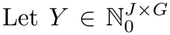 denote the observed count matrix for *J* spots and *G* genes, with *y*_*j,g*_ the count of gene *g* in spot *s*_*j*_ and 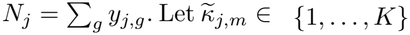 denote the unknown biological cell type associated with representation 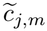, where *K* is the number of reference cell types, and let *µ*_*k,g*_ be the reference mean expression of gene *g* in type *k*. We modelled spot-level counts as

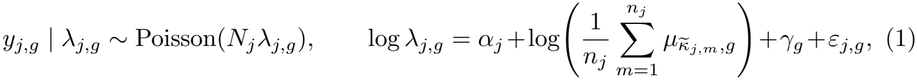

where *λ*_*j,g*_ is the normalized Poisson rate, *α*_*j*_ is a spot-specific effect, *γ*_*g*_ captures gene-specific platform differences and *ε*_*j,g*_ represents residual variation.

To incorporate spatial and morphological context, we constructed an undirected graph over the spot-restricted representations. For representation (*j, m*), we defined the joint spatial–morphological neighbourhood as

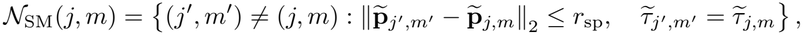

where *r*_sp_ is the spatial-neighbourhood radius. Thus, two representations were connected only when they were spatially close and belonged to the same morphology cluster. Let *ℰ*_SM_ denote the resulting set of undirected edges. We placed the Potts prior

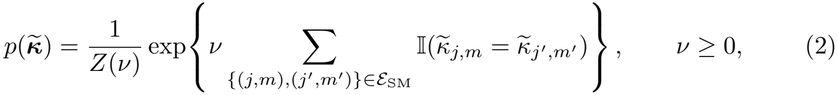

where *Z*(*ν*) is the partition function, *ν* controls the strength of local label agreement and 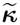 collects the labels of all spot-restricted representations. The reference means *µ*_*k,g*_ were estimated from the scRNA-seq reference. The spot-specific effects *α*_*j*_, gene-specific platform effects *γ*_*g*_ and residual scale *σ*_*ε*_ were estimated from the observed spot counts under the likelihood model. We denote the resulting fitted nuisance parameters by 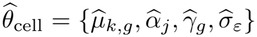. Combining the spot-level likelihood in Equation (1) with this spatial–morphological prior Equation (2) gives the posterior distribution of the complete label configuration. Conditional on *θ̂*_cell_, we estimated the labels by maximum a posteriori inference:

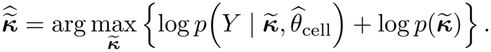

We optimized this objective with joint two-label iterative conditional modes updates. At each update, two representations within the same spot were assigned the label pair that maximized their joint conditional posterior, while all remaining labels were held fixed. The updates were repeated until the label configuration converged or the maximum number of iterations was reached; the explicit conditional update equations are provided in Supplementary Methods.

#### Gene expression decomposition

Let 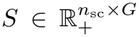 be the expression matrix of the *n*_sc_ reference cells and let 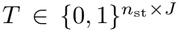 encode the spot membership of the *n*_st_ = Σ_*j*_ *n*_*j*_ spot-restricted representations. We introduced a non-negative mapping matrix 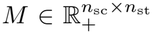, whose column *M*_*·ℓ*_ is a probability distribution over reference cells for spot-restricted representation *ℓ* (*ℓ* = 1, …, *n*_st_). Mapping was restricted to reference cells with the same inferred biological type as the target representation. The reconstructed representation-level and spot-level expression matrices are

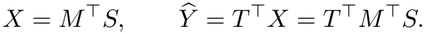

We estimated *M* by minimizing

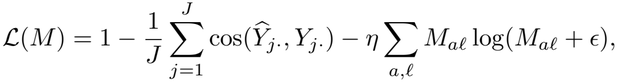

where *a* indexes reference cells, *η* controls the entropy penalty and *ϵ >* 0 ensures numerical stability. Each column of *M* was constrained to be non-negative and to sum to one, and entries mapping a reference cell to a target of a different inferred type were fixed to zero. The cosine term aligns reconstructed and observed spot profiles, while the entropy term discourages overly diffuse reference-cell mappings. Because individual reference cells rather than cell-type averages are mapped, the reconstruction can retain within-type transcriptional variation. This mapping therefore preserves cell-to-cell heterogeneity while remaining constrained by the observed spot-level measurements.

For a fully covered whole-slide cell *c*_*i*_ matched through *π* to a spot-restricted representation 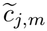, let *ℓ*(*j, m*) denote the corresponding row of *X*. We retained this representation-level profile as the fixed whole-cell expression anchor 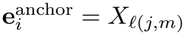. Profiles associated with partially covered cells were retained as spot-restricted estimates but were not treated as final whole-cell expression profiles; their whole-cell expression, together with that of unmeasured cells, was inferred in the subsequent whole-slide completion step.

#### Cell-type inference

The inferred labels were transferred through *π* to the corresponding measured whole-slide cells and retained as fixed anchors, denoted by 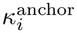. These measured-cell anchors remained fixed throughout the propagation procedure; only labels of unmeasured cells were updated. This step extends cell-type assignment beyond the sequenced spots while preserving the measured-region assignments. For an unmeasured cell *c*_*i*_, we defined the spatial–morphological neighbourhood

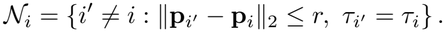

Here, *r* is the spatial-neighbourhood radius. Let 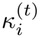 denote the current label at iteration *t*. At iteration *t*, only currently labelled neighbours were used:

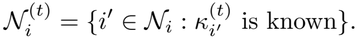

The label of each unmeasured cell was updated by the local maximum-a-posteriori rule

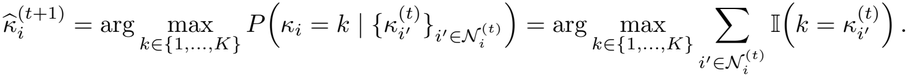

This update selects the cell type with the greatest local agreement; newly assigned labels could provide supervision in subsequent iterations. If no labelled neighbour was available, the cell was left unassigned until a later iteration. Iteration stopped when the fraction of changed unmeasured-cell labels fell below a prespecified tolerance or the maximum number of iterations was reached. The final whole-slide output is denoted by 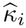, with 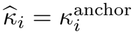 for measured cells and 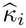 equal to the converged propagated label for unmeasured cells.

#### Gene-expression Completion

Fully covered cells provide expression anchors, whereas partially covered and unmeasured cells require whole-cell expression prediction. We therefore complete expression on the whole-slide cell graph rather than treating truncated spot-restricted profiles as final measurements. Only cells whose nuclei were fully covered by sequenced spots were used as fixed expression anchors. We denoted these anchor nodes by *V*_*K*_ and the remaining nodes requiring whole-cell expression prediction—comprising partially covered and unmeasured cells—by *V*_*U*_.

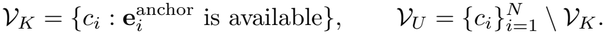

For each *c*_*i*_ *∈ V*_*U*_, expression was propagated only among spatial neighbours assigned the same final cell type from the preceding label-completion step:

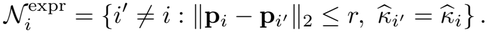

Within this neighbourhood, adaptive Gaussian weights based on whole-slide cell distances were row normalized to obtain 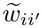. Let 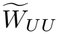 and 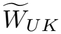 denote the corresponding weight-matrix blocks from unknown nodes to unknown and anchor nodes, respectively, and let *E*_*U*_ and *E*_*K*_ contain their expression profiles. The discrete harmonic condition is

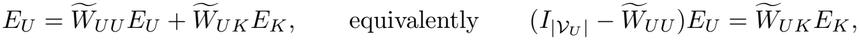

where 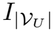 is the identity matrix with dimension equal to the number of nodes in *V*_*U*_. We approximated this solution by fixed-point iteration,

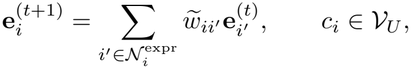

while 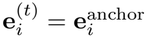 remained fixed for *c*_*i*_ *∈ V*_*K*_. The unknown profiles were iteratively updated until the change in the predicted expression profiles fell below a prespecified tolerance or the maximum number of iterations was reached. The harmonic extension is uniquely defined for each connected component containing at least one expression anchor; components without an anchor were not used for interpolation. The final whole-slide expression output is denoted by 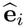: it equals 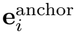 for fully covered cells and the converged interpolated profile for partially covered and unmeasured cells. This construction extends expression across the complete tissue section while avoiding propagation between different inferred cell types.

### Evaluation of reconstruction performance

We benchmarked all methods in two complementary settings. In the simulation benchmark, cell-level ground truth from Xenium-derived Visium-like data was used to generate spot-level measurements by aggregating cell-level counts within Visium-like capture areas. In the paired-section benchmark, Xenium and Visium measurements from matched sections were compared on common spatial grids because individual cells in adjacent sections cannot be matched one-to-one. Methods were compared using the same available input information whenever supported; methods that produced predictions only within sequenced regions were evaluated on those outputs, and their cell coverage was reported separately.

Cell-type reconstruction was assessed at both the composition and individual-cell levels. For each evaluation region, composition agreement was quantified using the Pearson correlation coefficient (PCC), root mean squared error (RMSE), structural similarity index (SSIM) and Jensen–Shannon (JS) divergence. Cell-type accuracy was reported separately for measured and unmeasured regions. Within measured spots, composition error and cell-assignment error were further distinguished by assessing whether disagreement arose from an incorrect regional composition or from assigning the correct composition to incorrect spatial cells.

Gene-expression reconstruction was evaluated using single-cell or within-type regional cosine similarity, the heterogeneity consistency score (HCS) and genome-wide spatial-structure consistency (Spearman_*I*_). HCS measures agreement in within-type expression variability, whereas Spearman_*I*_ measures the agreement between ground-truth and predicted Moran’s *I* values across all evaluated genes and cells. For paired sections, the number of reconstructed cells was additionally reported to quantify cellular coverage. For multi-dataset summaries, metrics were direction-aligned and normalized within metric before entropy-derived weights were used for aggregation; missing predictions were treated as incomplete coverage rather than as perfect scores. Complete metric definitions, implementation details and statistical procedures are provided in the Supplementary Methods.

## Data availability

All datasets used in this study are publicly available. For breast cancer, two Xenium FFPE human breast cancer datasets, one matched Visium human breast cancer dataset, and one matched breast cancer scRNA-seq reference dataset were obtained from the 10x Genomics official website (https://www.10xgenomics.com/products/xenium-in-situ/preview-dataset-human-breast). For colorectal cancer, one Xenium human colorectal cancer dataset, one matched Visium human colorectal cancer dataset, and one matched colorectal cancer scRNA-seq reference dataset were obtained from the 10x Genomics human colorectal cancer resource (https://www.10xgenomics.com/platforms/visium/product-family/dataset-human-crc). The Xenium human ovarian cancer dataset was downloaded from the 10x Genomics official website (https://www.10xgenomics.com/datasets/xenium-prime-ffpe-human-ovarian-cancer). The Visium normal human prostate FFPE dataset was obtained from https://www.10xgenomics.com/datasets/normal-human-prostate-ffpe-1-standard-1-3-0, and the Visium human prostate cancer FFPE dataset was obtained from https://www.10xgenomics.com/datasets/human-prostate-cancer-acinar-cell-carcinoma-ffpe-1-standard. The corresponding normal prostate and prostate cancer scRNA-seq reference datasets were curated from Shi et al. [45]. Source data are provided with this paper.

## Code availability

The MorEST source code is hosted on GitHub at https://github.com/Jialin77777/MorEST. Documentation is hosted on Read the Docs at https://morest.readthedocs.io/en/latest/.

## Ethics declaration

Not applicable.

## Author contributions

J.S., J.X. and J.M. conceived and designed the study. J.S., J.X. and J.M. developed the methodology and implemented the computational framework. J.S., M.S., and X.F. performed the experiments and analyzed the data. J.S., M.S. and X.F. contributed to data processing and interpretation of the results. Z.C., J.X. and J.M. supervised the study. J.S. wrote the initial draft of the manuscript. All authors reviewed and revised the manuscript and approved the final version.

